# A Pipeline for Efficient Room Temperature Fragment-Based Drug Discovery Using *in situ* X-ray Crystallography

**DOI:** 10.64898/2026.12.07.771690

**Authors:** Megan Lambert, Grant Watt, James Sandy, Halina Mikolajek, Sam Horrell, Jasmin C. Aschenbrenner, Blake H. Balcomb, Frank von Delft, Ralf Flaig, Guilherme De Freitas, John Z. Myers, Juan Sanchez-Weatherby, Amy J. Thompson, Rowan Walker-Gibbons, Hannah Walters-Morgan, Conor F. Wild, Mark A. Williams, Michael A. Hough

## Abstract

Fragment screening using X-ray crystallography is a key technique in the hit identification and lead discovery for structure-based drug design. These studies are usually carried out at cryogenic temperatures, but recent developments have made high-throughput fragment screening at room temperature viable. This has several complementary advantages, including observing alternative binding modes, identifying new binding sites, and removing cryo-cooling and crystal harvesting artefacts. All of this expands potential knowledge of the available chemical space for structure-based drug discovery. To enable this, we have developed an integrated pipeline using XChem and VMXi at Diamond Light Source from crystal growth to refined structures for efficient room-temperature *in situ* fragment screening. The pipeline assigns and dispenses fragments across multiple crystallisation drops and facilitates automated data collection and multi-crystal data processing for structural solution and user-driven ligand fitting and interpretation. The pipeline was applied to a room temperature *in situ* fragment screen of 249 compounds against Lysine Acetyltransferase 2B (KAT2B) and compared to an equivalent cryogenic fragment screen. Comparable numbers of fragment binding events were identified at the two temperatures with partial overlap between techniques. 33% of the 76 unique fragment hits were identified exclusively at room temperature. This work presents a new pipeline for automated room temperature fragment screening and suggests that conducting room temperature and cryogenic fragment screening in parallel may significantly enhance characterisation of binding pockets in drug discovery.

**Synopsis:** A pipeline to carry out efficient *in situ* fragment screening experiments at room temperature from crystals within crystallisation plates is presented. We describe the nature of the pipeline together with its application to a screen of 249 fragments to tumour suppressor protein KAT2B and the identification of 25 unique fragment binding events at room temperature.

## 1. Introduction

Fragment-based drug design (FBDD) using X-ray crystallography has become a key technique within the drug discovery pipeline (Bon et al., 2022; Hartshorn et al., 2005). In this approach, low molecular weight small molecule compounds termed “fragments” are soaked into protein crystals and the structures are analysed to assess fragment binding. The initial low-affinity binding events or “hits” are used to develop larger, higher-affinity compounds in an iterative cycle; with the aim of producing clinical lead compounds (AlKharboush et al., 2025; Grosjean and Biggin, 2026). Streamlined high-throughput pipelines have been developed for fragment soaking, crystal harvesting, and data collection at cryogenic temperatures; as well as bespoke data analysis and visualisation tools, which enable hundreds to thousands of fragment-soaked datasets to be routinely analysed (Douangamath et al., 2021; Kaminski et al., 2022; Lima et al., 2020; Wollenhaupt et al., 2021).

The XChem pipeline includes acoustic drop dispensing of fragment solutions into crystallisation drops, high-throughput harvesting using the Crystal Shifter (Wright et al., 2021), high-throughput unattended X-ray diffraction data collection, and sophisticated data analysis software such as PanDDA 2 (https://github.com/xchem/PanDDA2). This ensures a seamless workflow from protein to fragment hit identification at cryogenic temperatures (100 K). Another highly automated workflow uses the CrystalDirect system at EMBL, Grenoble, which uses a laser system to cut out protein crystals grown on a film before mounting them for cryogenic or room temperature (RT) data collection (Cipriani et al., 2012; Cornaciu et al., 2021; McCarthy et al., 2018; Zander et al., 2016). The methodology to conduct RT (∼293 K) fragment screening is far less developed. Comprehensive work comparing the outputs of fragment screening experiments at RT versus those at cryogenic temperature is currently lacking, so the benefits of their joint use are not fully understood. Recent studies suggest that observable changes could include the binding pose within a binding pocket or alternative binding pockets (Dunge et al., 2024; Günther et al., 2025; Skaist Mehlman et al., 2023; Stachowski and Fischer, 2026).

Mehlman *et al*. compared RT and cryogenic fragment screening for tyrosine phosphatase (Skaist Mehlman et al., 2023), demonstrating broad similarity between cryogenic and RT structures. However, some fragments presented in different poses within the same site, bound in new sites, or showed different solvation around fragments. Serial synchrotron crystallography has also been used to obtain RT data from 7 known binding compounds using microcrystals of soluble epoxide hydrolase (Dunge et al., 2024). Once again, RT and cryogenic structures showed largely similar ligand binding. Günther *et al*. performed a cryogenic and RT fragment screen using serial crystallography with 95 compounds against the antibiotic-resistance enzyme FosAKP, but found no unique or alternate binding conformations in the RT fragment binding events compared to cryo structures (Günther et al., 2025).

Here we describe a newly developed and implemented RT fragment screen pipeline at VMXi, Diamond Light Source, which we term “*in situ* FBDD” (Fig. 1). The pipeline combines XChem (Douangamath et al., 2021) with fully automated data collection on VMXi and multi-crystal data reduction pipelines developed at Diamond Light Source. The pipeline removes the need for cryoprotection and manual manipulation of crystals, making it easy to do in addition to the more labour intensive cryogenic XChem campaigns; and opens up more chemical space to explore for lead compound development. RT data are first obtained for the ground state (non-soaked) of a protein target to assess data quality at RT and calculate the minimum number of crystals required for complete data. Files containing sample information (i.e. groups of crystallisation drops) are generated and assigned to individual fragments to reach the target number of crystals. During pipeline development, we used thaumatin crystals as a test case to determine the best fragment solution dispensing point to preserve crystal quality. These files are then uploaded to the acoustic drop injection system (Echo^®^, Labcyte) to dispense fragment solutions into crystallisation drops. All datasets corresponding to a particular fragment soak are processed using the xia2.multiplex software (Gildea et al., 2022) to output a merged dataset for downstream use. The remainder of the workflow uses the standard XChem software tools through XChemExplorer (XCE) (Krojer et al., 2017) for ligand fitting, refinement and deposition to the Protein Data Bank (PDB).

**Figure 1:**
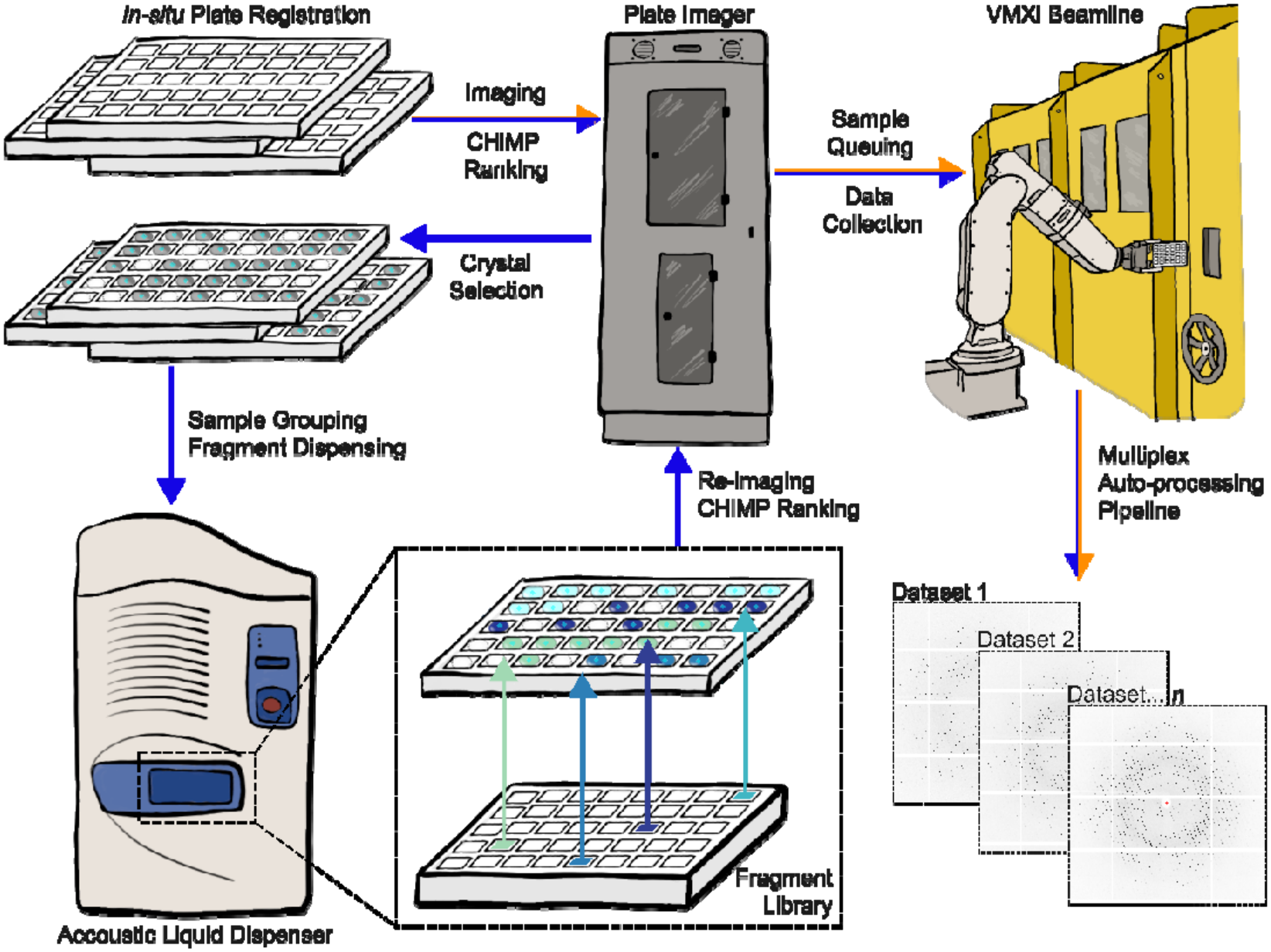
Workflow for RT fragment screening at VMXi. Crystallisation plates are registered with ISPyB/SynchWeb and placed in a plate imager/storage hotel at VMXi. Following imaging, crystals are detected and marked by CHiMP, and plates are transferred directly into the beamline for data collection and automatic data processing (orange path). For fragment screening, drops containing crystals are selected to receive fragments using CHiMP and DaRTFrag. Fragments from the selected library are dispensed using an acoustic liquid dispenser onto the crystallisation drops in the *in situ* plate, which is then sealed, re-imaged and crystals are re-ranked automatically by CHiMP (blue path). Plates then follow the standard VMXi data collection workflow.

To characterise the *in situ* FBDD pipeline, a fragment screen was conducted against the enzyme KAT2B, also known as p300/CBP-associated factor (PCAF). KAT2B is a histone acetyltransferase (HAT) that is part of a large histone-modifying protein complex (Simon et al., 2016). It regulates gene expression and protein function by transferring the acetyl group from acetyl-CoA to specific lysine residues on histones and several other non-histone proteins (Lee et al., 1993). Abnormal activity of KAT2B has been associated with many diseases, including breast cancer (Toth et al., 2012), dystrophic heart (Colussi et al., 2011) and Alzheimer’s disease (Duclot et al., 2010). Human KAT2B consists of three separate domains: a bromodomain, an E3 ubiquitin ligase domain, and a HAT domain. For this study, a fragment screen was conducted against the pharmaceutically relevant HAT domain. This domain exhibits a GCN5-related N-acetyltransferase fold comprising a central β-sheet flanked by α-helices, with several surface loops and a catalytic cleft containing the cofactor CoA bound in the active site (Clements et al., 1999).

The results of the RT fragment screen were compared with a conventional fragment screen featuring single crystal data collection at cryogenic temperature (100 K in this study). While similar numbers of fragment hits were observed in the RT and cryogenic screens, a minority were present in both, and many fragment hits were unique to each fragment screen. Conducting RT and cryogenic screens in parallel may therefore improve characterisation of druggable protein binding sites, potentially widening opportunities for fragment elaboration and drug design.

## 2. Methods

### 2.1. Expression and purification of the KAT2B HAT domain

The HAT domain of KAT2B was expressed with an N-terminal His-tag separated by a 3C protease cleavage site downstream of the lacUV 5 promoter in the pOPINF vector in Lemo21(DE3) *E. coli* cells. Protein overexpression was induced using 0.5 mM isopropyl-β-D-thiogalactopyranoside for 16 h at 16°C. KAT2B was purified by nickel affinity chromatography (3 mL Qiagen Nickel-NTA). The N-terminal polyhistidine tag was removed with recombinant poly histidine 3C protease, followed by reverse Ni-NTA to separate cleaved from uncleaved protein. This sample was further purified by gel filtration using a Superdex 75 16/60 column (GE Healthcare). The purified protein was concentrated to 20 mg/mL using Vivaspin centrifugal concentrators (Millipore) and stored at −80°C in 20 mM HEPES, pH 8.0, 200 mM NaCl, 5 mM β-mercaptoethanol (BME).

### 2.2. Protein crystallisation

All protein crystallisation experiments were set up using a Mosquito^®^ liquid handling robot (SPT Labtech), with crystals grown using the sitting drop vapour diffusion method. Thaumatin (Sigma-Aldrich) was purchased as a lyophilised powder and dissolved to a stock concentration of 50 mg/mL in distilled water. Thaumatin crystals grew in 750 mM sodium potassium tartrate dissolved in DTNB-saturated water, 100 mM ADA, pH 6.5, 25% (v/v) glycerol in MiTeGen In Situ 1™ plates (MiTeGen, InSitu-1™) after mixing 100 nL of 15 mg/mL protein solution with 100 nL of reservoir solution. All crystallisation plate reservoirs contained 35 μL of crystallisation solution.

For the cryogenic campaign, KAT2B protein was thawed and centrifuged at 14,100 × g for 10 min. Crystals grew in 100 mM Tris-HCl, pH 7.2 and 8% (w/v) PEG 8000 in MRC three-well plates (SWISSCI, 3W96T-UVP) after mixing 100 nL of 20 mg/mL protein solution with 100 nL of reservoir solution. These crystals were used for the fragment campaign at cryogenic temperature as well as for the preparation of a seed stock. For the RT campaign, KAT2B crystals grew in 10% (w/v) PEG 3350, 4.5% (w/v) PEG 8000 and 100 mM Tris-HCl, pH 7.0 in MiTeGen In Situ 1™ plates after mixing 200 nL of 15 mg/mL KAT2B solution with 70 nL of reservoir solution and 30 nL of seed stock at 1/10 dilution. Crystals were grown at 20°C and appeared within 24 h.

### 2.3. Single crystal cryogenic (100 K) data collection and processing of KAT2B

The XChem infrastructure available at Diamond Light Source is subdivided into two stages: the DMSO (dimethyl sulfoxide) tolerance test and fragment screening experiment. Plates were imaged in Formulatrix RI1000 imagers (Formulatrix Inc.) and crystallisation drops were ranked for targeting using TeXRank (Ng et al., 2014). To determine the solvent tolerance of KAT2B during 100 K data collection, crystals were incubated with DMSO at concentrations of 10%, 20%, and 30% (v/v), dispensed acoustically using an Echo^®^ 550 Series Liquid Handler (Labcyte) (hereafter referred to as ‘Echo^®^’), and incubated for 2 hours at RT. The Echo^®^ was used for all further dispensing throughout this study. Crystals were harvested using a Crystal Shifter (Oxford Lab Technologies) with the addition of 30% (v/v) PEG 400 as a cryoprotectant, mounted into loops and flash-cooled in liquid nitrogen. Diffraction data was collected and compared to the base diffraction. A DMSO concentration of 20% (v/v) and an incubation time of 2 hours were selected.

For fragment screening against KAT2B, a 249-compound subset of the DSi-Poised library (Cox et al., 2016) was used, with stock concentrations of 500 mM in 100% DMSO. Compounds were dispensed using the selected soaking conditions, corresponding to a final fragment concentration of 100 mM, and harvested as during the solvent tolerance test. The sample information was uploaded into ISPyB (Delagenière et al., 2011) using the SoakDB system. Diffraction data were collected at beamline I04 at Diamond Light Source at 100 K and automatically processed using one of the xia2.3dii, xia2.dials or autoPROC (Gildea et al., 2022; Winter et al., 2018) pipelines with default settings.

### 2.4. *Development of DaRTFrag for the In Situ* Multi-Crystal X-Ray crystallography pipeline

To enable high-throughput *in situ* FBDD a laboratory management system implemented in Python (https://www.python.org) called DaRTFrag (**Da**ta management for **R**oom **T**emperature **Frag**ment-Screening) was developed. DaRTFrag uses the ISPyB API (https://ispyb.readthedocs.io) to query the ISPyB database and extract sample information and associated data, the Pandas library (https://pandas.pydata.org) for data manipulation, and SQLite (https://www.sqlite.org) as a SQL database engine. It runs on Linux systems and requires ISPyB database credentials. DaRTFrag enables users to create their multi-crystal experiment in an automated fashion by assigning compounds to the appropriate drops based on pre-determined parameters. Only the drops classified as containing crystals with a confidence above 90% are used for fragment dispensing. DaRTFrag generates a local SQLite database with all available sample information that can be opened within the XCE graphical interface (Krojer et al., 2017). Since XCE is a filesystem-based program, all the files created by DaRTFrag follow the same naming convention. The processed multi-crystal data are also imported and reorganised for full compatibility with XCE and its data analysis tools.

In the DaRTFrag pipeline, the crystallisation plates are registered in ISPyB using the SynchWeb interface (Fisher et al., 2015) and stored in the Formulatrix imagers at the VMXi beamline. After imaging, CHiMP (**C**rystal **H**its **i**n **M**y **P**late), a software that uses machine learning to find crystals in drop images (King et al., 2024), is run. CHiMP can also provide dispensing point coordinates for acoustic compound dispensing via the Echo^®^. This is handled by the XChem CHiMP tool. The selected dispensing point is distant from both identified crystals and the edge of crystallisation drops. This approach minimises osmotic shock to crystals and the likelihood of dispensed compound solutions missing crystallisation drops. DaRTFrag uses the unique barcode of each plate, its associated sample information, and its CHiMP outcomes to create dispensing parameters for the Echo^®^.

### 2.5 Integration of the XChem CHiMP Detector tool for effective dispensing of fragments and fragment distribution

We performed soaking experiments with and without a CHiMP-calculated dispensing point using thaumatin crystals and a 100-compound subset of the EU open bind fragment screen. This was used to assess if adding a dispensing point would improve fragment dispensing. The number of crystallisation drops per fragment was typically 3-4. To compare the two methods, images from before and after fragment dispensing were visually inspected. Drops were marked as ‘missed’ following two criteria: appearance of a second drop not connected to the crystallisation drop in the after image, or no obvious visual change between before and after images that could be associated with successful dispensing and mixing.

## 3. New *in situ* multi-crystal RT workflow for fragment screening prior to data collection

The pipeline workflow is summarised in Figure 1. Crystallisation conditions were tested within MiTeGen In Situ 1™ plates and diffraction quality assessed to ensure their suitability for *in situ* FBDD. The fragment dispensing experiment was defined using DaRTFrag. For KAT2B, a minimum of 15 crystals were selected to create the sample groups for each fragment. The minimum number of drops per fragment was set to 2 to provide redundancy against a failure of data collection or soaking.

To determine solvent tolerance of KAT2B crystals for RT data collection, crystals were incubated with DMSO at concentrations of 2.5-20% (v/v) using the Echo^®^ for 2-24 hours at RT before testing for diffraction quality.

The use of DMSO increases the final concentration of typically water insoluble fragments that can be used to soak crystals. However, unlike the cryogenic method, at RT crystals will continue to interact with the DMSO throughout data collection, so lower concentrations of DMSO and fragments are typically used to increase the longevity of crystals and allow successful data collection. A DMSO concentration of 3.23% (v/v) and an incubation time of 2 hours prior to imaging was selected. 249 fragments from the DSi-Poised library were dispensed using the selected soaking conditions, corresponding to a fragment concentration of 16.1 mM. The dispensing point coordinates, volumes and well information were provided by DaRTFrag within a csv file, which was used by the Echo Plate Reformat software. To prevent the crystallisation plate reservoirs from emptying during the dispensing step (during which the crystallisation plate is inverted), reservoir solutions were removed from plates prior to insertion into the Echo^®^. Plates were resealed and transferred back into the Formulatrix imager after dispensing. Plates were re-imaged and analysed by CHiMP, which provided new crystal position coordinates for X-ray diffraction data collection.

### 3.1. *In situ* multi-crystal data collection at RT and data processing

60° Data collection wedges were collected for each crystal at VMXi (Sanchez-Weatherby et al., 2019; Sandy et al., 2024), using a 10 x 10 µm^2^ 16 keV X-ray beam and a 1.8 ms exposure time. This resulted in a consistent dose per 60° wedge of 270 kGy, as calculated using RADDOSE 3D (Dickerson et al., 2024; Zeldin et al., 2013). X-ray diffraction data were recorded using a Dectris EIGER 2X 4M at 20°C. Data from each crystal were automatically processed using xia2.dials (Winter et al., 2018) and datasets corresponding to the same fragments were merged using xia2.multiplex (Gildea et al., 2022). A single multi-crystal dataset for each fragment was selected using DaRTFrag, consistent with the file system organisation used by XCE (Krojer et al., 2017).

### 3.2. Modelling and assessment of fragment binding outcomes

Model building, refinement, and ligand binding analysis were conducted within XCE (Krojer et al., 2017). Initial electron density map calculations and refinement for each dataset were conducted using DIMPLE (Agirre et al., 2023) using PDB 4NSQ as the input model. Ligand restraints were generated using AceDRG or grade2 (Long et al., 2017; Smart et al., 2021). Ground-state models for the RT and cryo KAT2B apo datasets were initially generated using PanDDA2 (https://github.com/xchem/PanDDA2), which were refined against their respective PanDDA2 mean maps using COOT (Emsley et al., 2010). The refined ground-state models were used as a starting model for a second DIMPLE run. Ligand binding events were identified using PanDDA2. Fragments were either automatically modelled into PanDDA2 event maps or manually using COOT. The structures of protein-ligand complexes were iteratively refined and modelled using COOT and BUSTER (Vonrhein et al., 2024) with validation being conducted within XCE.

Fragment hits were ranked on a scale of 1 to 4. These were defined as: (1) clear, unambiguous density for the whole fragment present in both 2Fo-Fc and PanDDA2 event maps (Fig. S1a-b), (2) most or some density for the fragment visible in 2Fo-Fc maps with unambiguous density in PanDDA2 maps (Fig. S1c-d), (3) little or no evidence for the fragment in 2Fo-Fc maps, but with unambiguous density in PanDDA2 maps (Fig. S1e-f), and (4) no evidence for the fragment in 2Fo-Fc maps, with evidence for fragment binding observed in PanDDA2 maps but some ambiguity in ligand modelling (Fig. S1g-h). Hits that did not meet these criteria were rejected from further analysis, even in cases where some evidence of binding was observed but was too ambiguous to model. Coordinates, structure factors, and PanDDA2 event maps for all datasets were deposited in the Protein Data Bank (PDB).

## 4. Results

### 4.1. Fragment dispensing accuracy is improved by the XChem CHiMP detector tool

An important factor for a successful *in situ* fragment campaign is the targeted fragment dispensing into crystallisation drops in MiTeGen *In Situ* 1™ plates. Initially, dispensing targeted the centre of the crystallisation wells. This invariant centre point was not optimal, as many of the crystallisation drops were missed during dispensing due to the variable drop positions within wells (Fig. 2). Dispensing directly on top of crystals is also a risk, as the osmotic shock can damage the crystals, leading to poor diffraction or loss of diffraction altogether (Collins et al., 2017). CHiMP, a machine learning and drop recognition tool, as described in Methods 2.4 and 2.5, presents a solution to this problem by identifying crystal positions and a dispensing point. The dispensing point lies within the crystallisation drop but is distant from the crystals within the drop.

**Figure 2:**
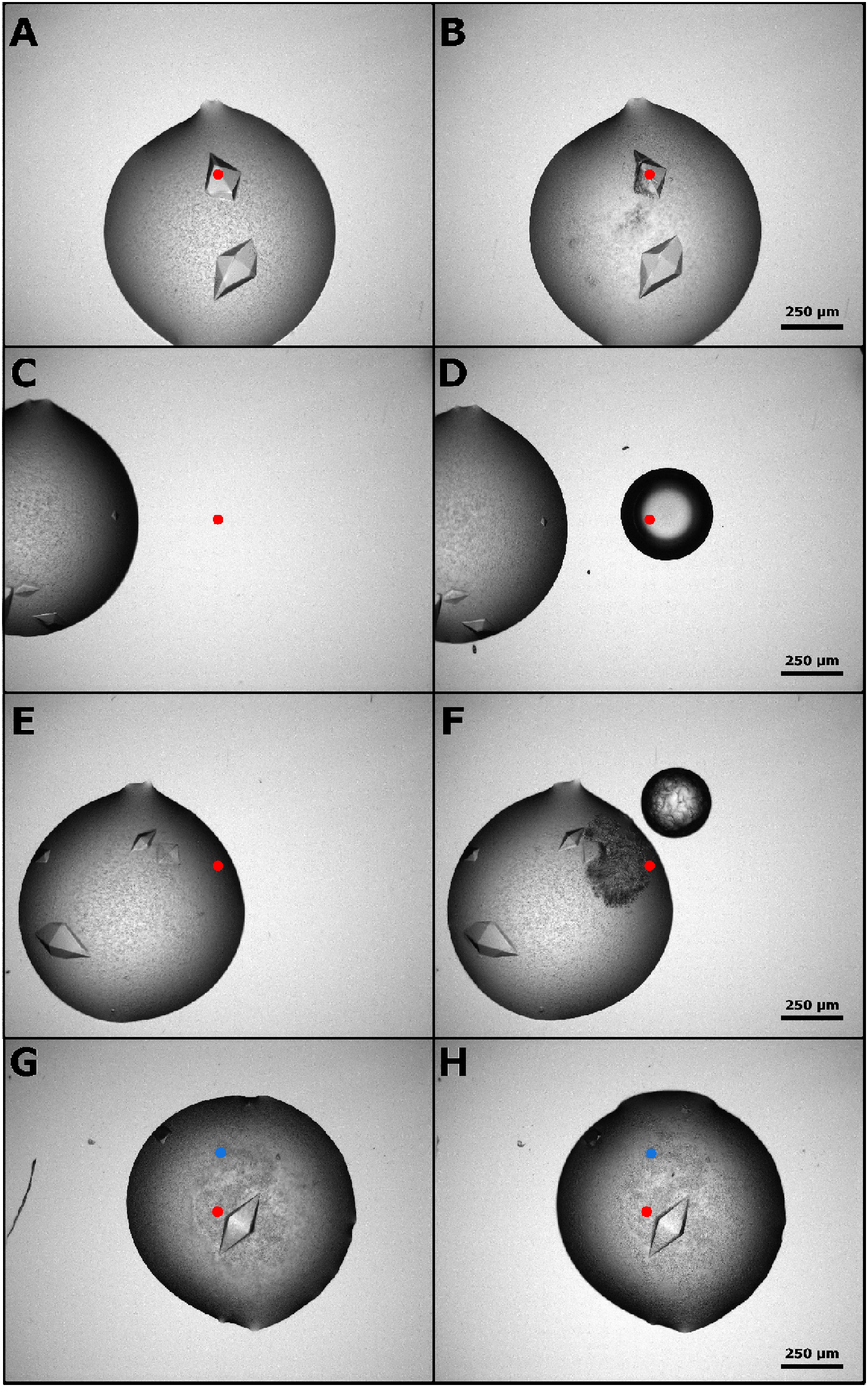
Crystal drop images showing examples of thaumatin crystals before (left) and after (right) fragment dispensing. Fragments were dispensed at (0,0) coordinates (red dot) without a dispensing point (A-F), or with a dispensing point as defined by the XChem CHiMP detector tool (G-H). (A-B) A crystal being damaged after a direct hit by the fragment droplets. (C-D) The crystallisation drop being missed entirely. (E-F) Splashing after dispensing. In this instance, the precipitation of fragment compound suggests that the dispensing still worked. (G-H) Successful fragment addition away from the crystal. Without the XChem CHiMP dispensing point (blue dot), the crystal would likely have been damaged (red dot).

When comparing fragment dispensing with and without a CHiMP-calculated dispensing point using thaumatin crystals, negative outcomes can be avoided by using the dispensing point (Fig. 2). Without it, in some cases fragment solutions were dispensed directly on top of or adjacent to crystals, which caused visible crystal damage (Fig. 2A). In other cases, the position of the crystallisation drop itself led to the dispensed fragment solution missing entirely (Fig. 2B) or splashing (Fig. 2C). With the dispensing point, fewer drops were identified with damaged crystals or unmixed fragment solution (Fig. 2D). We reasoned that the source of missed drops is an artifact of crystallisation drop setup rather than plate handling on VMXi. Utilising a dispensing point demonstrably improves fragment dispensing accuracy.

### 4.2. Temperature influences the fragment hit landscape for KAT2B

We sought to characterise the RT fragment screening pipeline in the context of a fragment screen similar in scale to a typical XChem campaign. We used KAT2B as a target, for which a 100 K (henceforth referred to as ‘cryogenic’) fragment screen had previously been conducted. Our goal was to maximise the similarity of the RT and cryogenic screens and subsequent data analysis, to allow comparison between the screen outcomes and assess their complementarity.

Initial solvent tolerance tests showed high crystal tolerance at up to 20% (v/v) DMSO for up to 3 hours, though with low tolerance after 24 hours. Given the time required for imaging and RT data collection, the latter was a crucial consideration. Crystals appeared unperturbed at 3.23% (v/v) DMSO after 24 hours. This concentration was therefore used for the RT fragment screen. The same 249 unique fragments from the DSi-Poised library were screened at both RT and cryogenic temperature. A total of 3 *in situ* 96-well plates (192 drops each), densely populated with crystals, were used during the RT experiment with a total collection time of 51 hours.

A total of 76 unique fragment binding events were identified across the RT and cryogenic screens, of which 13 were hits in both. Of the hits, 38 were observed only in the cryogenic screen and 25 only in the RT screen. The ground-state models of both fragment screens were validated and deposited in the Protein Data Bank (PDB) alongside the ligand-bound structures. A total of 47 cryogenic structures, ranging from 1.09 Å to 1.68 Å resolution, have been deposited into the PDB from this fragment screening campaign, with 4 cases of the same fragment binding event occurring at multiple sites within one structure to reach the 51 cryo hits reported. A total of 41 RT structures, ranging from 1.81 Å to 2.13 Å, have been deposited into the PDB, with 4 structures containing duplicate fragment binding events to give 38 total RT fragment binding events. We note that the circular resolution limit at 16 keV for the X-ray diffraction detector at VMXi is 1.8 Å, so RT data are limited in resolution.

The KAT2B HAT domain structure was crystallised in space group P2_1_ with the biological dimer made up of monomers from adjacent asymmetric units. The RT and cryogenic ground-state structures showed only small differences (0.559 Å RMSD for Cα atoms). In the cryogenic ground-state model, one copy of CoA is bound to each of the two protein chains in the ASU. The adenosine and 3′ phosphate groups of each CoA copy overlap at a crystallographic symmetry boundary, with the remainder diverging to interact with their associated protein chain. For the RT ground-state structure, only a small portion of each CoA copy could be modelled. In the cryo ground-state structure, entire CoA molecules could be modelled. However, CoA showed high variation in ligand-bound structures. For cryogenic ligand-bound structures, in some cases both CoA copies could be modelled as in the ground state. In others, electron density was inscrutable for the overlapping adenosine and 3′ phosphate groups. The presence of β-mercaptoethanol in the crystallisation solution caused further complications when modelling CoA, by forming disulphide adducts with Cys547, which displaced CoA. For each structure, CoA was modelled fully, partially, or not at all, according to the most obvious state discernible from the 2Fo-Fc electron density maps. BME was also modelled when discernible.

Fragments bound primarily to 4 main sites: near the β1-loop-α1 region at the dimer interface (Site 1), the active site (Site 2), α5 and the nearby loop (Site 3), and the α3–loop–β6 interface (Site 4) (Fig. 3). While all RT and most cryogenic hits are limited to these Sites, five cryogenic hits bind to various locations on the protein surface. Site 1 exhibited the greatest structural variation amongst ligand-bound structures, with more variability evident in RT structures (Fig. 3).

**Figure 3:**
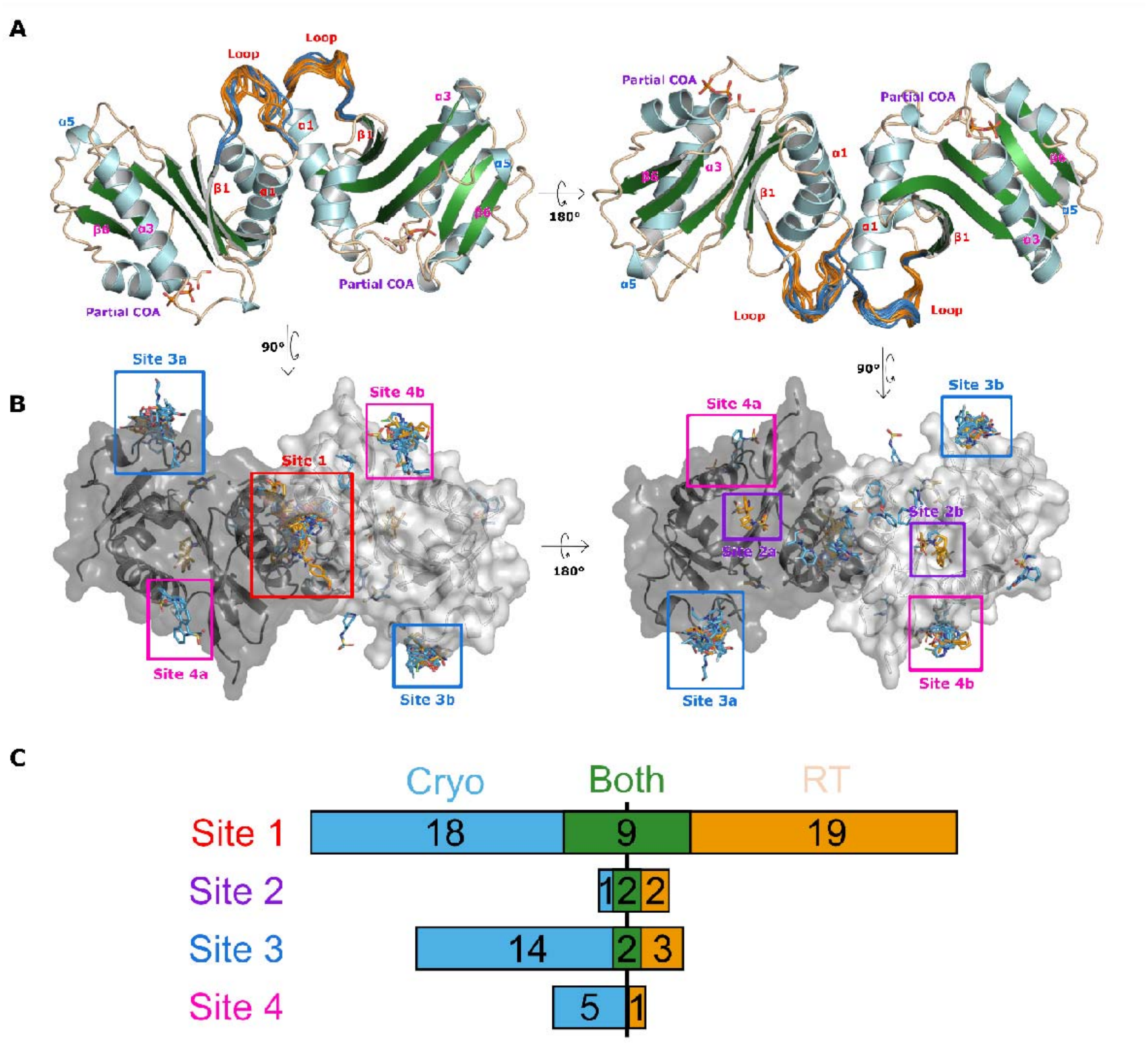
The KAT2B biological dimer and fragment binding events, solved by X-ray crystallography at cryogenic and room temperature. A) A cartoon representation of the KAT2B ground-state structure coloured by secondary structure with α-helices in light blue, β-sheets in green, and loops in wheat. The α1-Loop-β1 region depicted shows all aligned fragment-bound cryogenic (blue) and RT (orange) structures. Fragments are not shown. B) A transparent Surface representation over a cartoon of the ground-state biological dimer coloured black and white for monomer a and b, respectively. All cryogenic and RT fragment binding events are represented as sticks coloured blue and orange, respectively. Binding events have been grouped into four sites where several fragments have been observed. Site 1 (red) is formed by the α1-Loop-β1 region, which registered 27 cryogenic and 28 RT binding events. Sites 2a and 2b (purple) are located around KAT2B’s CoA binding site with 3 cryogenic and 4 RT binding events. Sites 3a and 3b (blue) are located around α5 and a symmetry-related crystal contact with 16 cryogenic and 5 RT binding events. Sites 4a and 4b (magenta) are formed by α3, β6, and a symmetry-related monomer with 5 cryogenic and 1 RT binding event(s). All images were made using PyMOL (Schrödinger,LLC, 2024). C) A visual representation of the unique binding events in cryogenic, RT, or both structures across all sites.

#### 4.2.1. Temperature-dependent variation among conserved hits: binding evidence and fragment poses

13 fragment binding events were observed in both RT and cryogenic fragment screens at equivalent sites (Fig. 3c). Many of these complementary hits showed little variation in binding mode between screens. For example, Z1688504114 (51AE (Cryo) and 50YO (RT) adopts the same binding pose, held in place by Pi-stacking interactions with Tyr640. The only differences in the structures are the additional water molecules observed in the cryogenic structure (Fig. 4G-I), which may be a result of its higher resolution. However, there are cases of major and minor binding pose alterations. The most significant change is observed for Z239136710 (51AD (Cryo) and 50YG (RT)), which binds in Site 1 at RT and cryogenic temperatures, but with a 90° rotation of the entire fragment (Fig. 4A-C). This entirely alters the fragment-protein interactions between temperatures. At cryogenic temperatures, both Z239136710 N1 and N3 form hydrogen bonds to Asn693 OD1, and Z239136710 oxygen to the Asn508 mainchain nitrogen, in addition to Gln505 and Lys506 via a water network (Fig. 4A). At RT, interactions with Asn693 are absent, as are those with Gln505 and Lys506 due to displacement of the water network. Z239136710 oxygen forms a hydrogen bond with Asn501 ND2 instead of Asn508, the latter instead forming a hydrogen bond to Z239136710 N3 as the hydrogen bond acceptor. The Lys506 side chain moves 1.9 Å to form a cap over Site 1 (Fig. 4B-C). Z1349163663 (51AF (Cryo) and 50XU (RT)) in Site 1 shows a well-conserved binding mode between cryogenic and RT datasets, forming a hydrogen bond between Z1349163663 N4 and the main chain oxygen of Phe539. Anti-parallel stacking between Z1349163663 N4 and O1 against OE1 and NE1 of Gln505 is also conserved between temperatures (Fig. 4D-F). The only difference is the presence of a water molecule hydrogen bound to Z1349163663 N4 (Fig. 4D), but this is likely a feature of differences in resolution limit. Z1688504114 (51AE (Cryo) and 50YO (RT)) in Site 2 also shows little variation between cryogenic and RT structures. At cryogenic temperatures, Z1688504114 is coordinated in Site 3 through π-stacking of its trimethylpyrazole ring against Tyr640, as well as by hydrogen bonds to four water molecules. However, no evidence for the terminal nitrile group is present in the PanDDA2 event map. At RT, only two water molecules (and hydrogen bonds) could be modelled; however, evidence was present for the entirety of Z1688504114. Z422344882 (51AX (Cryo) and 50XZ (RT)) also shows a subtle difference between cryogenic and RT structures. A conserved hydrogen bond between Z422344882 S1 and the main chain oxygen of Tyr640 anchors the fragment in Site 3 at both temperatures (Fig. 4J-K). The only difference in binding pose is a 90° rotation of the 2-Oxopiperazine group around N2 of Z422344882 between temperatures (Fig. 4L).

**Figure 4:**
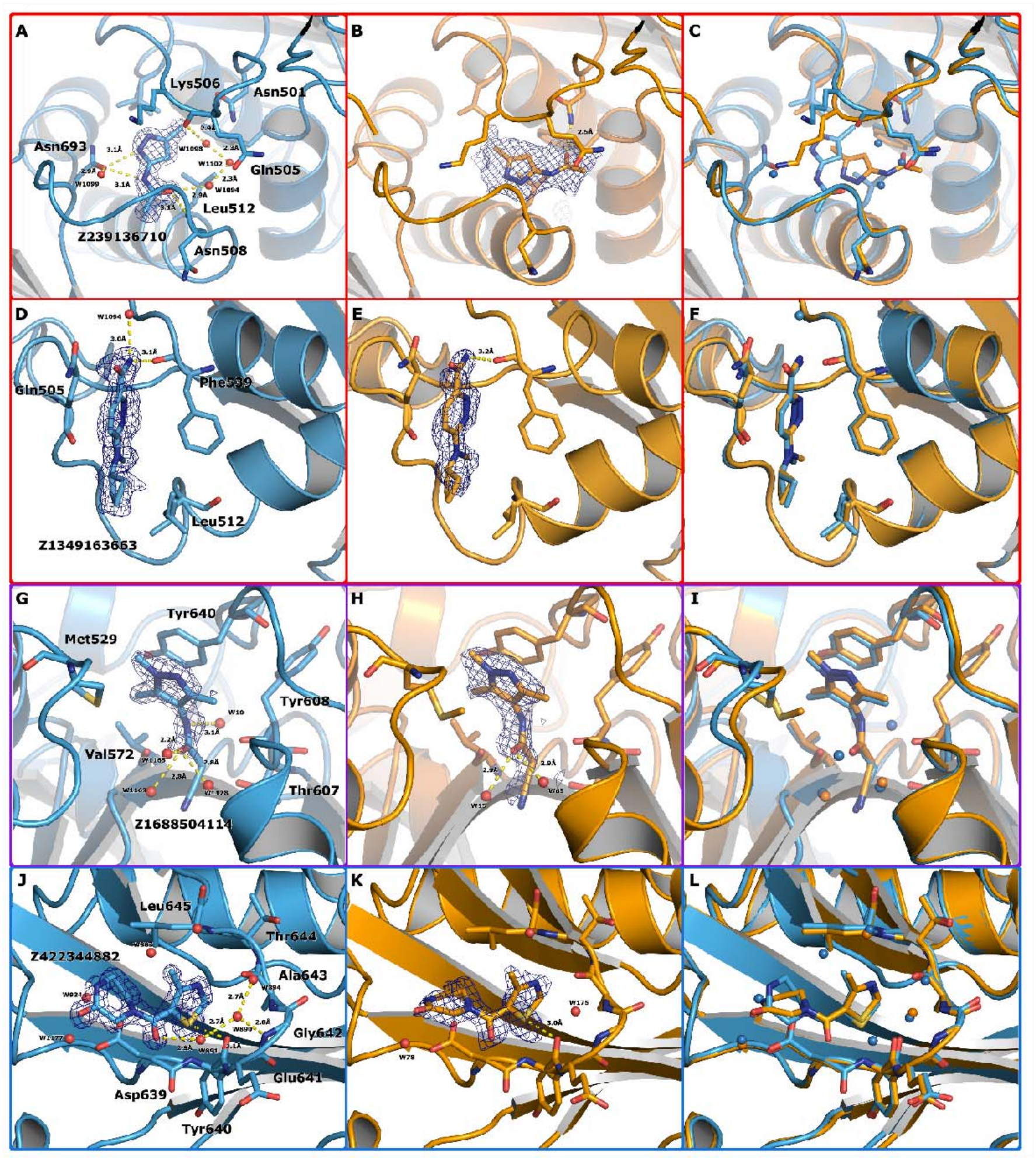
A comparison of KAT2B fragment binding events observed during RT and cryogenic fragment screens. Left-hand side panels (A, D, G, and J) show cryogenic structures, middle panels (B, E, H, and K) show RT structures, and right-hand side panels (C, F, I and L) show aligned cryogenic and RT structures. A-C: KAT2B with fragment Z239136710 (51AD (Cryo) and 50YG (RT)) binding event in Site 1. D-F: KAT2B with fragment Z1349163663 (51AF (Cryo) and 50XU (RT)) binding event in Site 1. G-I: KAT2B with fragment Z1688504114 ((51AE (Cryo) and 50YO (RT)) in Site 2. J-L: KAT2B with fragment Z422344882 (51AX (Cryo) and 50XZ (RT)) binding event in Site 3. All protein structures are represented as cartoons, with specific amino acids and ligands displayed as sticks and coloured by atom type, and water molecules as spheres. Structures solved under cryogenic conditions are coloured light blue and RT structures are coloured orange, in aligned structures (C, F, I, and L) water molecules are coloured to match the temperature they were observed in. PanDDA2 event maps are displayed for individual cryogenic and RT data as a dark blue mesh. Fragment binding event location is represented by the coloured box around individual images, as defined in Figure 3; Red for Site 1, Purple for Site 2, and Blue for Site 3. All images were made using PyMOL (Schrödinger,LLC, 2024).

#### 4.2.2. Temperature-specific hits form the majority across all KAT2B binding sites

A total of 25 fragment binding events were unique to the RT fragment screen. Such RT only hits were all identified in Sites 1-4 as defined in Fig. 3, with the majority binding in Site 1 (19/25). A selection of these RT only fragment binding events is shown in Fig. 5. Z2856434892 (50YV) bound in Site 1, forming a hydrogen bond between Z2856434892 O1 and ND2 of Asn501 (Fig. 5A). Z198195770 (50XX) bound in Site 1 in two alternate conformations (Fig. 5B). Z198195770A O2 forms a hydrogen bond with Asn501a ND2 and Water 104, and Z198195770A N1 also forms a hydrogen bond with Asn501a OD1. Z198195770A N2 and N3 also form a hydrogen bond with the main chain oxygen of Pro507b. Z198195770B appears to be the far less prominent binding mode, only forming one hydrogen bond between O1 and Asn501b ND2. Z24758179 (50VP) bound in Site 1 (Fig. 5C), anchored by hydrogen bonds between Z24758179 O4 and Gln505 NE2, O3 and the Asn508a backbone N, and O2 and Asn501 ND2. Z1530301542 (50YN) also binds in Site 1 (Fig. 5D), though the PanDDA2 event map is less clearly defined. A hydrogen bond forms between Z1530301542 N2 and Gln505b OE1. For the remaining selection (Fig. 5E-I), binding appears not to be mediated by hydrogen bonds, but by accommodation within hydrophobic pockets.

**Figure 5:**
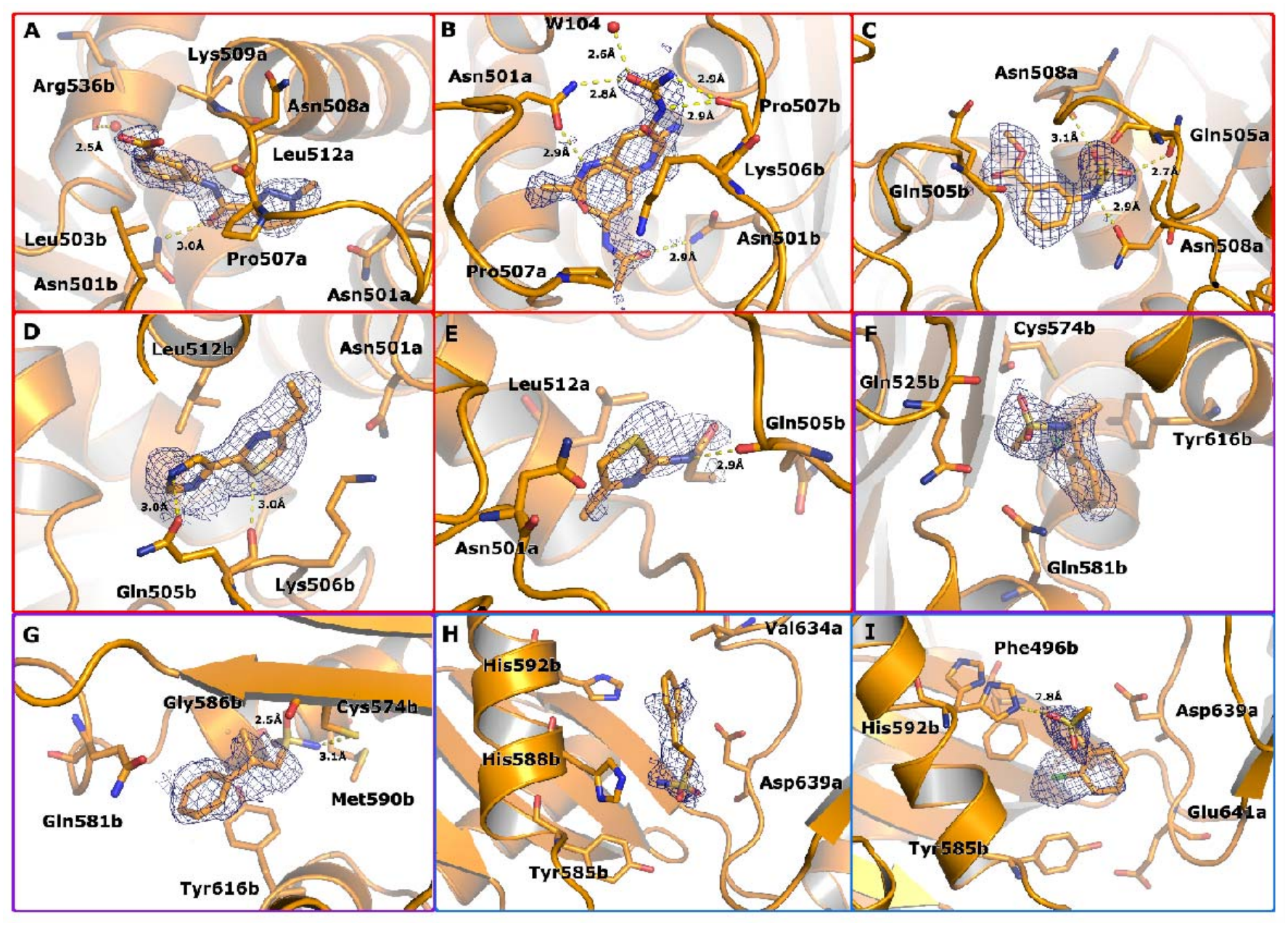
A selection of KAT2B fragment binding events unique to RT structures. A) KAT2B with Z2856434892 (50YV) binding event in Site 1. B) KAT2B with Z198195770 (50XX) binding event in Site 1. C) KAT2B with Z24758179 (50VP) binding event in Site 1. D) KAT2B with Z1530301542 (50YN) binding event in Site 1. E) KAT2B with Z30820160 (50YS) binding event in Site 1. F) KAT2B with Z133729708 (50XN) binding event in Site 2. G) KAT2B with Z1407673036 (50YL) binding event in Site 2. H) KAT2B with Z1407673036 (50YL) binding event in Site 3. I) KAT2B with Z133729708 (50XN) binding event in Site 3. All protein structures are shown as cartoons, with fragments and individual amino acids represented as sticks and coloured by element. Waters are represented as red spheres. PanDDA2 maps are displayed as dark blue mesh. Hydrogen bonds within 2.5-3.1 Å are represented by yellow dashed lines between interacting atoms. Fragment binding event location is represented by the coloured box around individual images, as defined in Figure 3; Red for Site 1, Purple for Site 2, and Blue for Site 3. All images were made using PyMOL (Schrödinger,LLC, 2024).

A total of 38 fragment hits were unique to the cryogenic fragment screen. Like the RT screen, Site 1 was the most populated with fragment hits (18/38). Unlike the RT screen, these were not the majority, as hits were also abundant in Site 3 (14/38). Additionally, five fragment hits were found in isolation at various positions on the protein surface; these were considered likely to be artefacts of crystallisation and/or cryo-cooling.

## 5. Discussion

### 5.1. Throughput and ease-of-use of the pipeline

The *in situ* FBDD pipeline enables *in situ* RT fragment screening experiments by implementing extensive automation throughout the process (Fig. 1). This approach leverages the highly successful XChem pipelines while adding specific functionality for *in situ* FBDD experiments. Sample preparation is simplified, as crystals don’t need to be harvested after the addition of fragments, greatly reducing the sample preparation time. The automated nature of the experiment means that *in situ* FBDD is well suited to run during unsociable hours in a similar manner to the well-known unattended data collection approach. The CHiMP detector and classifier on VMXi (King et al., 2024) proved useful for calculating how to automatically distribute the fragments by counting crystals per drop. This approach considers inconsistent crystal growth across the same crystallisation plate and helps users carry out fragment screening in a fast and automated manner. For the KAT2B example, typical throughput was ∼150 datasets from individual crystals per hour, corresponding to approximately 12 fragments per hour. This reflects a deliberately conservative experimental design for increased redundancy; subsequent analysis suggests fewer crystals were needed per fragment. This throughput was much higher using the new workflow than would be achievable without it. The throughput achieved for any particular project will depend on multiple factors, including crystal symmetry (fewer crystals required for higher symmetry), presence or absence of preferred orientations of crystals and the number of crystals per crystallisation drop. Prior characterisation of the crystal system at RT is an effective way to assess these variables and plan an effective experiment.

### 5.2. Comparison of room temperature and cryogenic fragment screens

By using the same fragment library at RT and cryogenic temperature, we can effectively compare the effects of temperature, soaking time, and multi-crystal analysis on fragment binding. Four binding sites were identified for KAT2B in RT and cryogenic experiments, alongside some disparate fragment-binding events, which were exclusive to cryogenic data. Notably, the majority of RT-exclusive hits bound at Site 1, outnumbering cryogenic-exclusive hits. While also abundant at Site 1, the cryogenic screen yielded the majority of all hits in Sites 3 and 4.

By incorporating the RT screens, 25 additional hits were identified compared to the cryogenic screen alone. Additionally, cases of minor to major changes in binding pose were identified for hits found at both temperatures.

While the experiments were made as similar as possible, certain differences were inherent to the experimental approaches used for each. As a test of the *in situ* FBDD pipeline, we purposely took a conservative approach regarding DMSO/fragment concentration to ensure longevity of soaked crystals. RT datasets were comprised of data from multiple crystals rather than the single-crystal datasets per fragment typically used in cryogenic screens. Cryogenic screen datasets were obtained to higher resolution than at RT in part due to limitations on the detector size at the VMXi beamline.

Comparing the outcomes of fragment screens obtained under RT and cryogenic conditions requires consideration of crystal handling throughout preparation for X-ray data collection. Crystal soaking is conducted within the crystallisation plate at RT. Data are then measured directly from plates at RT using a multi-crystal approach, or at cryogenic temperatures after harvesting and cryocooling, with the addition of extra cryoprotectant as necessary. Where hits are obtained at RT but not at cryogenic temperatures, this could be due to several factors, including structural changes during cryoprotection and cryo-cooling causing the bound ligand to dissociate from the protein. Structural changes could include rearrangements in water networks, changes in side chain rotamer conformations, or larger shifts in protein backbone or flexible loops. Where hits are observed at cryogenic temperature but not RT, this could arise from the stabilisation of mobile loops which stabilise ligand binding, or because shorter soak times enable higher fragment and DMSO concentrations to be tolerated by crystals.

### 5.3. Advantages of an *in situ* multi-crystal approach for fragile crystals and weak ligands

Many high-value drug discovery targets such as membrane proteins and protein-protein complexes tend to produce fragile crystals (Kermani, 2021). Avoiding the need to harvest crystals or add cryoprotectant after soaking is beneficial for fragile crystals, due to reduced physical damage of the crystals caused by physical manipulation, osmotic stress or ice formation. Screening at RT, therefore, may enable a broader range of targets to be considered suitable for high-throughput fragment screening approaches. By combining multiple datasets across several crystals we enable statistical crystallography, greatly increasing the multiplicity and data quality to increase confidence in the detection of typically weak binding fragments.

## 6. Conclusions

A highly automated workflow has been developed to enable efficient *in situ* FBDD from multiple crystals as a complementary method to cryogenic FBDD. Using KAT2B as a case study, we have observed comparable numbers of fragment binding events at RT and cryogenic temperature, with a considerable number of unique events in RT and cryogenic structures. Our data provide evidence that additional binding site information may be gained by a parallel approach that would be missed by using only one technique. Therefore, routine use of both cryogenic and *in situ* FBDD data may consistently expand the numbers of observed binding events and aid in the characterisation of novel binding sites for FBDD projects, accelerating drug discovery.

## Supporting information

Supplemental table: RT hits data

Supplemental table: 100K hits data

## Acknowledgements

This research is supported by the EU project Fragment-Screen, grant agreement ID: 101094131, funded by the Horizon Europe program of the European Commission to M.A.H and F.V.D. The Crystallisation Facility at Harwell is supported by Diamond Light Source Ltd and the Research Complex at Harwell. We acknowledge access to Diamond Light Source beamlines VMXi and I04, and the XChem facility. John Myers contributed to this work while undertaking a summer studentship at Diamond Light Source as a student at the University of Oxford. We acknowledge the assistance of Genevieve Evans and Tim Dudgeon with bulk PDB depositions, James P. Hall for his help and support with SynchSOAP and ISPyB, and Fiona Sorrell for insightful discussion of the manuscript.

## Data availability

Coordinates and structure factors for the structures described have been deposited in the worldwide Protein Data Bank with accession numbers given in Tables 1 and S1.

## Author Contribution Statement

M.L., J.S., H.M., J.S.W., R.F. & M.A.H.: conceptualisation.: M.L, J.S., J.S.W., H.M., J.Z.M., R.F., R.W-G, H.W-M., investigation. M.L., G.W., J.S., H.M., S.H., J.Z.M., J.S.W., A.J.T.: formal analysis. M.L., J.S., J.C.A., B.H.B., F.V.D., G.D.F., A.J.T., R.W-G., C.F.W., M.A.W. & M.A.H.: methodology. M.L., G.D.F., R.W-G., C.F.W., M.A.W.: Software. M.L., G.W., J.S., H.M., S.H., J.S.W., A.J.T., H.W-M.& M.A.H.: writing—original draft. G.W., J.S., H.M., S.H., J.C.A., D.H.B., R.F., J.S.W. & M.A.H.: writing—review and editing. M.A.H & F.V.D: funding acquisition.

## Supporting information

### Manual control options

Where more fine-grained control over the experiment is desired, several of the steps in the pipeline can also be performed manually. Manual selection of where to dispense in the crystallisation drops can be implemented by selecting the new “Mark Dispensing” button on the “Container” page in SynchWeb and choosing where to dispense on the drop image. This action overwrites the CHiMP compound-dispensing coordinates. On the same SynchWeb page, users can also decide in which drops to dispense into by selecting the “9 - 3D crystals” option from the dropdown menu of each drop to be added to the experiment. Finally, a “minimum number of drops” parameter can be used for the fragment assignment step. This allows users to decide how much of each compound is to be dispensed, if they do not wish to rely on crystal counts.

**Figure S1:**
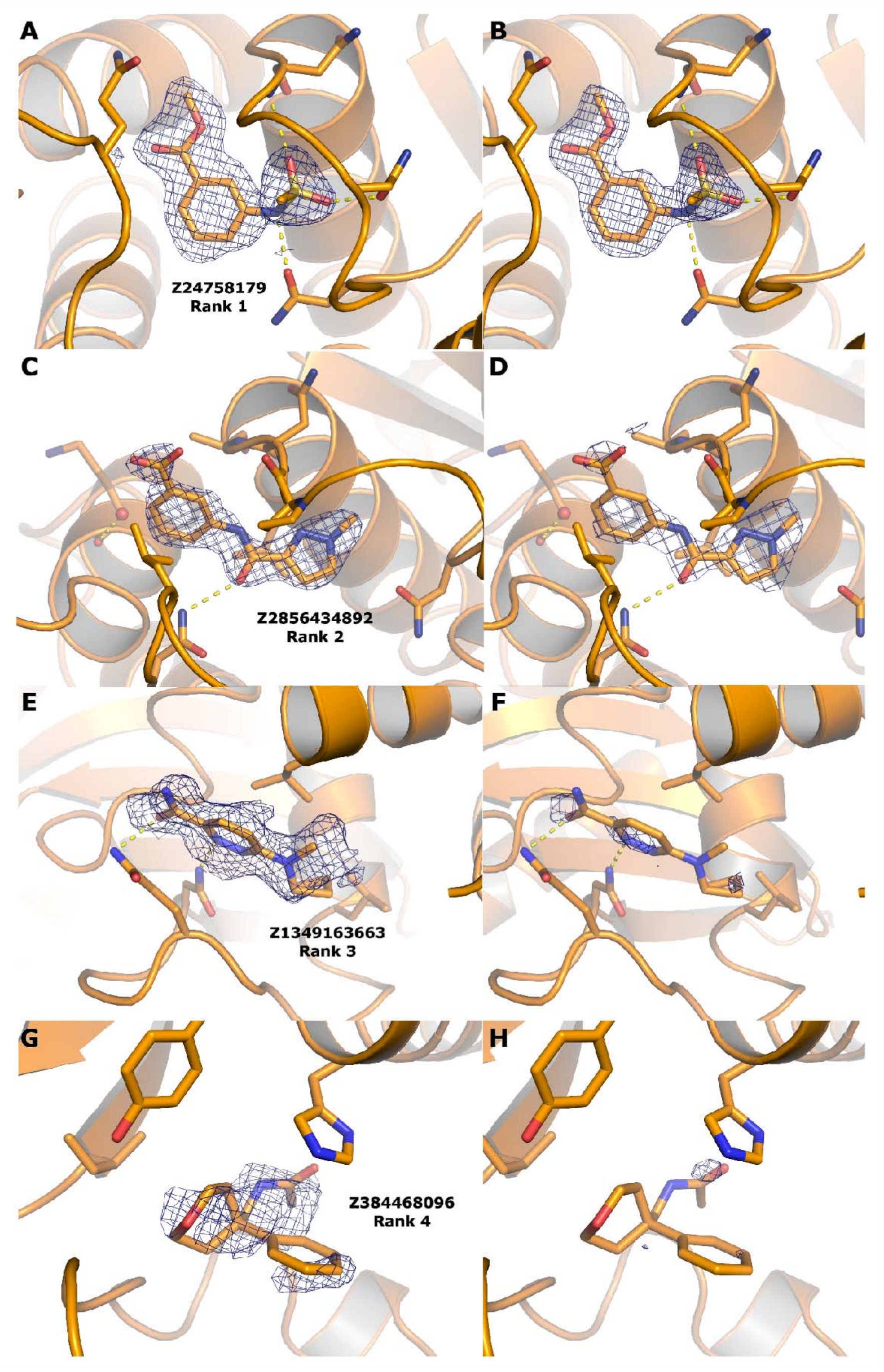
Representative examples of structures, PanDDA2 event maps and 2Fo-Fc electron density maps for hits categorised 1-4, as defined in section 3.2. Each example is taken from the RT fragment screen. Left column panels (A, C, E, G) show ligands overlaid with PanDDA2 event maps; right column panels (B, D, F, H) show ligands overlaid with 2Fo-Fc maps contoured at 1.0 σ. Ranks 1-4 are represented by panels A-B (Z24758179), C-D (Z2856434892), E-F (Z1349163663), and G-H (Z384468096), respectively. All protein structures are represented as cartoons, with specific amino acids and ligands displayed as sticks and coloured by atom type, and water molecules as spheres. All images were made using PyMOL (Schrödinger,LLC, 2024).

**Table S1:** Example data reduction and refinement values for KAT2B structures in space group *P*1211 from the cryogenic and RT fragment screens. Data for the remaining structures is given in SI tables.

|  | **KAT2B-Z1688504114** | **KAT2B-Z422344882** | **KAT2B-Z1349163663** | **KAT2B-Z239136710** | **KAT2B-Z1688504114** | **KAT2B-Z1349163663** | **KAT2B-Z239136710** | **KAT2B-Z422344882** |
|---|---|---|---|---|---|---|---|---|
| Data Collection Temperature (K) | 293 | 293 | 293 | 293 | 100 | 100 | 100 | 100 |
| Wavelength (Å) | 0.7749 | 0.7749 | 0.7749 | 0.7749 | 0.9795 | 0.9795 | 0.9795 | 0.9795 |
| Resolution range (Å) | 49.5-1.86 (1.91-1.86) | 60.1-1.97 (2.04 -1.97) | 60.1-1.89 (1.95-1.89) | 31.0 -1.91 (1.97-1.91) | 59.9-1.4 (1.42-1.40) | 34.0-1.32 (1.33-1.32) | 34.0-1.31 (1.32-1.31) | 48.9-1.32 (1.33-1.32) |
| Unit cell (Å, ˚) | 37.27 87.37 60.5 90 96.6 90 | 37.283 87.23 60.41 90 96.2 90 | 37.14 87.03 60.45 90 96.3 90 | 37.12 87.06 60.45 90 96.3 90 | 37.28 86.57 60.20 90 95.9 90 | 37.12 86.48 60.39 90 96.0 90 | 37.11 86.63 60.4 90 96 90 | 36.9 85.9 59.7 90 96.0 90 |
| Total reflections | 299254 (9470) | 281057 (12448) | 388012 (13263) | 887676 (33725) | 279453(17715) | 315650 (16051) | 320552 (15702) | 326324 (23454) |
| Unique reflections | 32265 (1548) | 27181 (1328) | 30639 (1500) | 29688 (1492) | 74617(5519) | 88442 (6320) | 90571 (6519) | 85963 (6226) |
| Multiplicity | 9.3 (6.1) | 10.3 (9.4) | 12.7 (8.8) | 29.9 (22.6) | 3.7(3.2) | 3.6 (2.5) | 3.5 (2.4) | 3.8 (3.8) |
| Completeness (%) | 99.74 (97.05) | 99.99 (100.00) | 100.00 (100.00) | 100.00 (100.00) | 100.0 (99.9) | 99.6 (96.6) | 99.50 (97.50) | 99.2 (97.9) |
| Mean I/sigma(I) | 11.7 (1.1) | 10.4 (1.7) | 10.9 (1.1) | 7.9 (0.6) | 7.7 (1.1) | 8.1 (1.1) | 9.4 (1.1) | 7.6 (1.1) |
| Wilson B-factor (Å<sup>2</sup>) | 26.0 | 25.1 | 24.2 | 27.6 | 14.3 | 12.4 | 14.8 | 11.9 |
| R-pim | 0.089 (1.632) | 0.094 (0.975) | 0.118 (1.467) | 0.124 (6.616) | 0.053 (0.776) | 0.050 (0.767) | 0.043 (0.584) | 0.055 (0.636) |
| CC<sub>½</sub> | 0.971 (0.046) | 0.988 (0.374) | 0.996 (0.348) | 0.996 (0.342) | 0.998 (0.337) | 0.998 (0.355) | 0.997 (0.562) | 0.997 (0.77) |
| R-work | 0.1777 | 0.1748 | 0.1695 | 0.1717 | 0.2039 | 0.1846 | 0.1871 | 0.1787 |
| R-free | 0.1922 | 0.1908 | 0.1923 | 0.1943 | 0.2403 | 0.213 | 0.2168 | 0.2076 |
| Protein atoms | 2630 | 2633 | 2651 | 2642 | 2763 | 2720 | 2734 | 2755 |
| Ligand atoms | 54 | 41 | 49 | 28 | 149 | 174 | 160 | 74 |
| Solvent atoms | 196 | 175 | 164 | 165 | 411 | 461 | 486 | 501 |
| RMSD (bonds, Å) | 0.012 | 0.011 | 0.012 | 0.012 | 0.016 | 0.017 | 0.016 | 0.016 |
| RMSD (angles, ˚) | 1.38 | 1.35 | 1.34 | 1.38 | 1.55 | 1.54 | 1.55 | 1.48 |
| Ramachandran favored (%) | 99.06 | 99.06 | 99.06 | 98.44 | 99.06 | 99.06 | 99.38 | 99.38 |
| Ramachandran allowed (%) | 0.31 | 0.31 | 0.31 | 0.94 | 0.62 | 0.62 | 0.31 | 0 |
| Ramachandran outliers (%) | 0.62 | 0.62 | 0.62 | 0.62 | 0.31 | 0.31 | 0.31 | 0.62 |
| Clash score | 3.58 | 2.83 | 2.42 | 1.69 | 6.26 | 9.53 | 9.03 | 4.5 |
| Average B-factor (Å<sup>2</sup>) | 32.1 | 29.79 | 29.29 | 33.74 | 21.3 | 19.17 | 21.92 | 19.01 |
| macromolecules | 30.58 | 28.6 | 27.87 | 32.57 | 18.75 | 16.16 | 18.83 | 16.04 |
| ligands | 61.25 | 81.85 | 77.29 | 111.97 | 33.04 | 36.27 | 37.93 | 42.2 |
| solvent | 44.47 | 35.56 | 37.94 | 39.22 | 34.15 | 30.44 | 34.04 | 31.87 |
| PDB Code | 50YO | 50XZ | 50XU | 50YG | 51AE | 51AF | 51AD | 51AX |

